# Development of KASP markers for southern anthracnose resistance, clover rot resistance and freezing tolerance in red clover (*Trifolium pratense* L.)

**DOI:** 10.64898/2026.12.09.772562

**Authors:** Michelle M. Nay, Åshild Ergon, Wilbert Luesink, Christoph Grieder, Roland Kölliker, Tim Vleugels

## Abstract

Red clover (*Trifolium pratense* L.) is an important forage legume in temperate grassland systems, but its productivity is constrained by southern anthracnose (SA), clover rot (CR) and insufficient freezing tolerance (FT). Previous genome-wide association studies (GWAS) identified genomic regions associated with these traits, providing opportunities for the development of molecular markers. The objectives of this study were to develop Kompetitive Allele-Specific PCR (KASP) markers targeting genomic regions associated with SA resistance, CR resistance and FT, and to evaluate their potential for marker-assisted selection.

Candidate single nucleotide polymorphisms (SNPs) were selected from published GWAS studies conducted at the accession level (i.e., using phenotypic averages and allele frequencies as input data) conducted on the EUCLEG diversity panel and bulked segregant analyses on independent genetic material. Twenty-four candidate SNPs were selected for KASP assay development, of which 20 were successfully converted into functional markers. Marker performance was subsequently evaluated at the individual plant level using 16 red clover accessions representing contrasting phenotypes and marker genotypes.

Most markers revealed the expected association, with favourable alleles occurring at higher frequencies in resistant or tolerant plants than in susceptible or sensitive plants. The strongest associations were observed for SA resistance, where markers SA_07 and SA_10 emerged as promising candidates for marker-assisted selection. In contrast, markers targeting CR resistance and FT displayed limited predictive ability at the individual plant level.

These results demonstrate that the successful conversion of GWAS signals into breeder-ready KASP markers is trait-dependent in red clover. More broadly, the study highlights the difficulties of translating marker–trait associations into practical breeding tools in an outcrossing, highly heterozygous species. Future marker development will likely benefit from higher-density SNP datasets, fine-mapping of promising genomic regions and haplotype-based approaches. The results further demonstrate that rigorous validation at the individual plant level is essential, as accession-level associations do not necessarily translate into predictive markers for practical breeding applications.

## 1. Introduction

Red clover (*Trifolium pratense* L.) is a key perennial forage legume for sustainable and productive grassland systems in temperate regions and is cultivated across approximately four million hectares globally (Annicchiarico et al., 2015). Its ability to fix atmospheric nitrogen, combined with a high and stable forage protein content, makes red clover an important component of sustainable livestock production systems and contributes to reducing dependence on external nitrogen inputs (Reckling et al., 2016; Greveniotis et al., 2025). In addition, red clover provides valuable ecosystem services including carbon sequestration, water retention and support of pollinator populations (Zhao et al., 2020). As an outcrossing species, red clover cultivars are created through population breeding, resulting in high levels of genetic and phenotypic diversity within cultivars (Boelt et al., 2015). Breeding programmes focus on improving complex traits such as forage yield, persistence, forage quality and resistance or tolerance to major biotic and abiotic stresses (Taylor, 2008; Boller et al., 2010).

Important constraints to red clover cultivation include diseases such as southern anthracnose (SA) and clover rot (CR) and insufficient freezing tolerance (FT). SA is caused by the hemibiotrophic fungus *Colletotrichum trifolii* Bain and Essary and has become an increasing threat in Europe, partly driven by rising summer temperatures (Boller et al., 2010). The disease causes stem lesions, wilting and ultimately plant death, leading to substantial yield losses (De Silva et al., 2017). CR is caused by the necrotrophic fungus *Sclerotinia trifoliorum* Erikss., a soil-borne pathogen that can survive for several years as sclerotia and is favoured by humid environmental conditions (Saharan and Mehta, 2010; Vleugels et al., 2013). Resistance to CR is generally considered to be quantitatively inherited, although its genetic basis remains poorly understood (Klimenko et al., 2010; Vleugels and Van Bockstaele, 2013). FT is a third key component of red clover persistence, particularly in regions characterized by harsh winters. Substantial genetic variation exists for FT, making it an important target for selection and breeding (Bertrand et al., 2016; Zanotto et al., 2021; Zanotto et al., 2023).

To better understand the genetic architecture of these key breeding traits, extensive phenotypic and genomic analyses were conducted within the EUCLEG project (Skøt et al., 2024). A diversity panel of 396 predominantly European red clover accessions was phenotyped for SA resistance, CR resistance and FT, and genotyped using pooled genotyping-by-sequencing (pool-GBS). The resulting phenotypic and genotypic datasets enabled genome-wide association studies (GWAS) to identify genomic regions associated with variation in these traits. Frey et al. (2022) evaluated the collection for resistance to SA and CR using controlled inoculation assays and identified substantial phenotypic variation, several resistance-associated loci and multiple candidate genes, including a major quantitative trait locus (QTL) for SA resistance and several QTLs for CR resistance. Zanotto et al. (2023) assessed FT in the same germplasm collection and likewise observed considerable phenotypic variation, identifying multiple genomic regions and candidate genes associated with FT. Together, these studies provided the first comprehensive characterization of phenotypic variation and the genetic architecture underlying SA resistance, CR resistance and FT in a diverse red clover germplasm panel. The identified loci and candidate genes represent valuable targets for the development of molecular markers that can support genomics-assisted breeding and accelerate the development of more resilient red clover cultivars.

While these studies identified genomic regions and candidate genes associated with SA resistance, CR resistance and FT, translating such discoveries into practical breeding tools remains a major challenge. The conversion of trait-associated loci into validated breeder-ready markers remains a major bottleneck in the implementation of genomics-assisted breeding (Collard and Mackill, 2008; Rasheed et al., 2017). Marker-assisted selection (MAS) can improve selection efficiency by enabling the indirect selection of favourable alleles, thereby reducing the reliance on extensive phenotypic evaluations and accelerating breeding progress, particularly for traits that are difficult, costly or environmentally dependent to phenotype (Collard and Mackill, 2008). Kompetitive Allele-Specific PCR (KASP) markers, a homogeneous fluorescence-based SNP genotyping platform patented by LGC Genomics, have emerged as one of the most widely adopted marker systems for practical breeding applications (He et al., 2014; Semagn et al., 2014). KASP genotyping assays are based on co-dominant SNP markers and combine high accuracy, low cost and high throughput, making them particularly suitable for large-scale screening of breeding populations (Semagn et al., 2014). The successful conversion of GWAS-derived SNP markers into KASP markers has recently been demonstrated for shade tolerance and seed protein content in soybean (*Glycine max*), (Jia et al., 2024; Li et al., 2024). These examples illustrate how genomic discoveries can be translated into breeder-friendly assays for routine MAS.

The genomic regions associated with SA resistance, CR resistance and FT identified by Frey et al. (2022) and Zanotto et al. (2023) therefore represent promising targets for KASP marker development in red clover. The objectives of this study were (1) to develop KASP markers targeting genomic regions associated with SA resistance, CR resistance and FT, and (2) to assess their predictive ability and utility for marker-assisted selection in red clover breeding programmes.

## 2. Materials and Methods

### 2.1. Candidate SNP selection

Candidate SNPs for marker development were selected based on previously published GWAS efforts for SA resistance, CR resistance and FT (Frey et al., 2022; Zanotto et al., 2023), complemented by data from a bulk segregant analysis for SA resistance (Frey, 2023). The evaluated traits represented distinct and unrelated stress responses, as phenotypic values for SA resistance, CR resistance and FT showed little correlation across accessions (Supplementary Figure S1). The bulk segregant analysis was conducted on F_2_ progenies from a bi-parental cross between a resistant and a susceptible red clover genotype (Frey, 2023). The GWAS for the three traits were conducted on the same EUCLEG diversity panel comprising 396 predominantly European red clover accessions.

An initial list of candidate SNPs was compiled from significantly associated SNPs reported in the original studies (Frey et al., 2022; Zanotto et al., 2023), using the red clover reference genome of cv. Milvus (De Vega et al., 2015). To extend this list, all datasets were re-analysed using the phenotypic data and SNP datasets of reads mapped to the Milvus and the recent reference genome of cv. HEN17 (Bickhart et al., 2022; Vleugels et al., 2024). Genome-wide association analyses were conducted in the GAPIT package following the approach of Vleugels et al. (2024), using four complementary association models (MLM, MLMM, FarmCPU and BLINK). Population structure and genetic relatedness among accessions were accounted for through the inclusion of principal components and a kinship matrix. The analyses were performed on the full EUCLEG diversity panel and on a subset of the panel considering only breeding material and registered varieties. For each GWAS analysis, the 25 highest ranking SNPs of each analysis were added to the list of candidate SNPs.

In a second step, allele frequency distributions were plotted against phenotypic values for each candidate SNP to assess whether one of the alleles consistently co-segregated with resistance/tolerance or susceptibility/sensitivity (Supplementary Tables S1–S3). SNPs displaying clear allele–phenotype relationships across all accessions or among accessions from the same geographical background (Figure 1) were shortlisted for further evaluation. For FT, particular attention was given to the Czech subset of the EUCLEG diversity panel, where allele frequency–phenotype relationships were highly pronounced (Supplementary Table S3). To maximize the likelihood of successful marker conversion, BAM files generated within the EUCLEG genotyping effort were inspected for additional polymorphisms surrounding each target SNP. Sequence variants potentially interfering with primer binding were documented and provided to LGC Genomics for assay design. Following this quality control step, eleven, seven and six candidate SNPs were selected for SA resistance, CR resistance and FT, respectively (Table 1; Supplementary Table S4).

**Figure 1:**
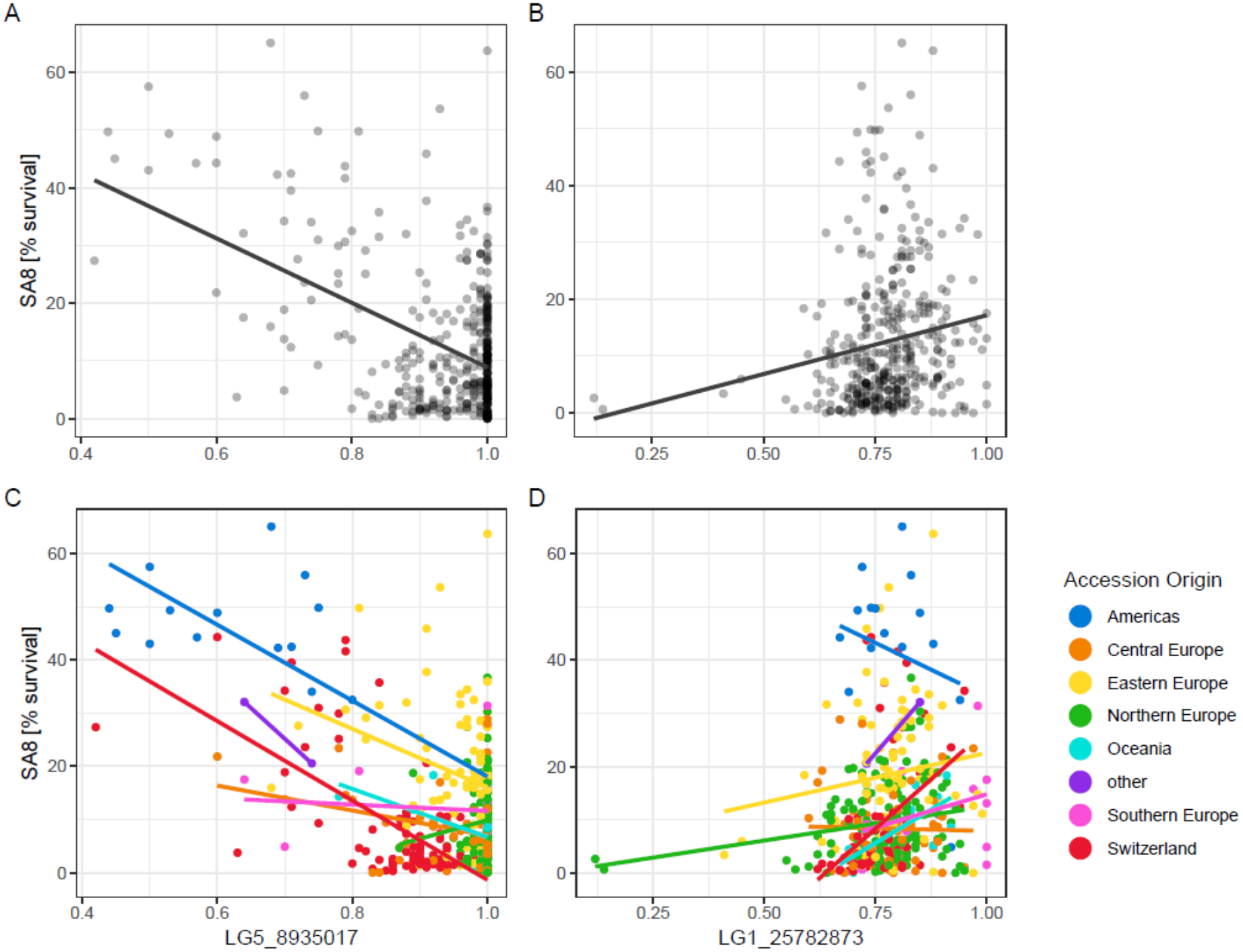
Relationship between SNP allele frequency and phenotype used during candidate SNP selection. Percentage of survival to a mix of eight southern anthracnose isolates tested in Frey et al. (2022) in relation to allele frequency at SNPs LG5_8935017 (A&C) and LG1_25782873 (B&D) on the Milvus reference genome is shown. Linear regressions across all accessions are shown in plots A and B, whereas plots C and D show regressions for individual geographical regions. (A & C) Example of a candidate SNP considered suitable for marker-assisted selection; (B & D) Example of a SNP significantly associated with the trait in Frey et al. (2022) but not considered suitable for marker development.

**Table 1:** Candidate SNPs selected for KASP marker development. For each SNP, the target trait, marker name, original SNP name, reference genome, chromosome (or scaffold), genomic position, and target trait are provided.

| **Target trait** | **Marker name** | **SNP name** | **Reference genome** | **Chromosome** | **Position** |
|---|---|---|---|---|---|
| Southern anthracnose (SA) | SA_01_HChr3_26771 | NC_060061.1_26771_C.T | HEN-17 | 3 | 26771 |
|  | SA_02_MChr5_8935017 | LG5_8935017 | MILVUS | 5 | 8935017 |
|  | SA_03_MChr7_6283075 | LG7_6283075 | MILVUS | 7 | 6283075 |
|  | SA_04_HChr7_33891428 | NC_060065.1_33891428_A.C | HEN-17 | 7 | 33891428 |
|  | SA_05_MChr6_6283040 | LG6_6283040 | MILVUS | 6 | 6283040 |
|  | SA_06_MChr7_9184189 | LG7_9184189 | MILVUS | 7 | 9184189 |
|  | SA_07_MChr2_4421395 | LG2_4421395 | MILVUS | 2 | 4421395 |
|  | SA_08_HChr5_48459195 | NC_060063.1_48459195_T.C | HEN-17 | 5 | 48459195 |
|  | SA_09_HChr3_52345763v2 | NC_060061.1_52345763_A.C | HEN-17 | 3 | 52345763 |
|  | SA_10_HChr3_52345870 | NC_060061.1_52345870_C.T | HEN-17 | 3 | 52345870 |
| Clover rot (CR) | CR_01_MChr1_7249476 | LG1 7249476 | MILVUS | 1 | 7249476 |
|  | CR_02_MScaf30853_561 | scaf30835 561 | MILVUS | scaf30835 | 561 |
|  | CR_03_HChr2_3344027 | NC_060060.1_3344027_G.C | HEN-17 | 2 | 3344027 |
|  | CR_04_MScaf509_74106 | scaf509_74106 | MILVUS | scaf509 | 74106 |
|  | CR_05_MScaf1864_1986 | scaf1864_1986 | MILVUS | scaf1864 | 1986 |
|  | CR_06_MChr6_10632383 | LG6 10632383 | MILVUS | 6 | 10632383 |
|  | CR_07_MScaf1001_30481 | scaf1001 30481 | MILVUS | scaf1001 | 30481 |
|  | CR_08_MScaf399_63604 | scaf399_63604 | MILVUS | scaf399 | 63604 |
| Freezing tolerance (FT) | FT_01_MChr1_10733810 | LG1_10733810 | MILVUS | 1 | 10733810 |
|  | FT_02_MScaf153_142327 | scaf153_142327 | MILVUS | scaf153 | 142327 |
|  | FT_03_MScaf1414_9867 | scaf1414_9867 | MILVUS | scaf1414 | 9867 |
|  | FT_04_MChr2_23261531 | LG2_23261531 | MILVUS | 2 | 23261531 |
|  | FT_05_MScaf617_10001 | scaf617_10001 | MILVUS | scaf617 | 10001 |
|  | FT_06_MChr1_11608488 | LG1_11608488 | MILVUS | 1 | 11608488 |

### 2.2. Plant material and phenotyping

Marker validation was conducted using a selected test set of red clover accessions representing contrasting allele frequencies at the SNPs listed in Table 1, as well as contrasting phenotypes for SA resistance, CR resistance and FT. This test set, which contains accessions that were previously included in the EUCLEG diversity panel, was supplemented with an independent validation set of breeding material that was not used in the original GWAS analyses (Table 2). For SA resistance, the accessions EUC_TP100 (Aa5675), EUC_TP047 (Columba), and EUC_TP060 (Milonia) were selected from the EUCLEG diversity panel, while ‘AGS_TP1935’, AGS_TP2235’ and ‘NPZ_223242’ were included as independent validation accessions. For CR resistance, accessions EUC_TP006 (AberClaret), EUC_TP129 (Linus), and EUC_TP284 (Bern_76) were selected from the EUCLEG panel, and ‘Tandy’ and ‘ILVO_Tp1704’ were included as validation material. For FT, accessions EUC_TP186 (TPD-05-15-3129), EUC_TP214 (Brisk) and EUC_TP219 (Garant) were selected from the EUCLEG panel, while the Czech breeding populations ‘DLF1’ and ‘DLF2’ were included as validation accessions.

**Table 2:** Red clover accessions included in the marker validation study.

| **Trait** | **Accession** | **EUCLEG ID** | **Source** |
|---|---|---|---|
| SA | Aa5675 | EUC_TP100 | EUCLEG panel |
| SA | Columba | EUC_TP047 | EUCLEG panel |
| SA | Milonia | EUC_TP060 | EUCLEG panel |
| SA | NPZ_223242 |  | Breeding material DSV |
| SA | AGS_TP1935 |  | Breeding material Agroscope |
| SA | AGS_TP2235 |  | Breeding material Agroscope |
| CR | AberClaret | EUC_TP006 | EUCLEG panel |
| CR | Linus | EUC_TP129 | EUCLEG panel |
| CR | Bern_76 | EUC_TP284 | EUCLEG panel |
| CR | Tandy |  | ILVO cultivar |
| CR | ILVO_Tp1704 |  | Breeding material ILVO |
| FT | TPD-05-15-3129 | EUC_TP186 | EUCLEG panel |
| FT | Brisk | EUC_TP214 | EUCLEG panel |
| FT | Garant | EUC_TP219 | EUCLEG panel |
| FT | DLF1 |  | Breeding material DLF |
| FT | DLF2 |  | Breeding material DLF |

In contrast to the original EUCLEG studies, where genotypic and phenotypic analyses were performed at the accession level using pooled DNA samples, the present proof-of-concept study evaluated marker performance at the individual plant level. Leaf material for DNA extraction was sampled from individual plants and freeze-dried for subsequent genotyping. Plants were phenotyped for SA and CR resistance as described by Frey et al. (2022). For both traits, leaf material was collected prior to inoculation, after which plants were challenged with the respective pathogen and disease resistance was assessed at the individual plant level. For SA resistance, plant vigour after infection was scored on a scale from 1 (highly vigorous) to 9 (dead plant), whereas CR resistance was scored on a scale from 1 (highly vigorous) to 5 (dead plant)(Frey et al. (2022). FT was evaluated according to Zanotto et al. (2023) with minor modifications. Individual plants dying at the highest test temperature (-7 °C) were classified as sensitive. Leaf material from plants tested at this temperature had been collected prior to testing. Plants surviving the lowest test temperatures (-14 °C and -12 °C) were classified as tolerant, and leaf material from these plants were collected after testing. For populations where the number of survivors at these temperatures was too low, survivors from -9 °C were also classified as tolerant (collected either before or after testing). For visualization and subsequent marker validation analyses, tolerant and sensitive plants were assigned to resistant/tolerant (R) and susceptible/sensitive (S) groups, respectively.

### 2.3. KASP genotyping and marker evaluation

A total of 2112, 900 and 3960 plants were phenotyped for SA resistance, CR resistance and FT, respectively. Within each accession, approximately 25–30 resistant/tolerant plants and 25–30 susceptible/sensitive plants were selected for genotyping. Because of the high SA resistance level of TP1935, only 10 susceptible plants could be genotyped, whereas 60 plants from the resistant group were genotyped. Leaf tissue samples were collected from all selected plants and submitted to LGC Genomics GmbH (Berlin, Germany) for DNA extraction and KASP genotyping. Per plant, four to nine leaf discs (6 mm diameter) were sampled. Following assay development by LGC Genomics, 20 of the 24 candidate SNPs were successfully converted into KASP markers and retained for further evaluation (Supplementary Tables S1–S3). For all markers, genotypes were encoded according to the number of copies of the putatively favourable allele (r): 0 = homozygous susceptible (ss), 1 = heterozygous (rs), and 2 = homozygous favourable (rr). Missing or ambiguous genotype calls were treated as missing data.

### 2.4. Statistical analysis

Genotype calls generated by LGC Genomics were subsequently combined with the corresponding phenotypic data to assess the predictive ability of individual markers and their suitability for marker-assisted selection. Data analysis was performed in R version 4.5.1, implemented in RStudio version 2023.03.0 (R Core Team, 2022; RStudio Team, 2022). All statistical tests were conducted at the significance level of α = 0.05. Pearson correlation coefficients were calculated to assess the relationship between genotypes of closely linked markers, using genotype scores encoded as 0, 1 and 2 for individuals with non-missing genotype data for both markers.

## 3. Results

### 3.1. Allele frequency shifts between resistant and susceptible pools

The distribution of genotypes within R and S groups was evaluated for the 20 successfully converted KASP markers (Table 3; Figure 2). Across all traits, 14 of the 20 markers showed a higher frequency of the putatively favourable allele in the R group than in the S group, while one marker showed equal allele frequencies in both groups, indicating that most markers retained the expected association following conversion from GWAS-derived SNPs to KASP assays.

**Figure 2:**
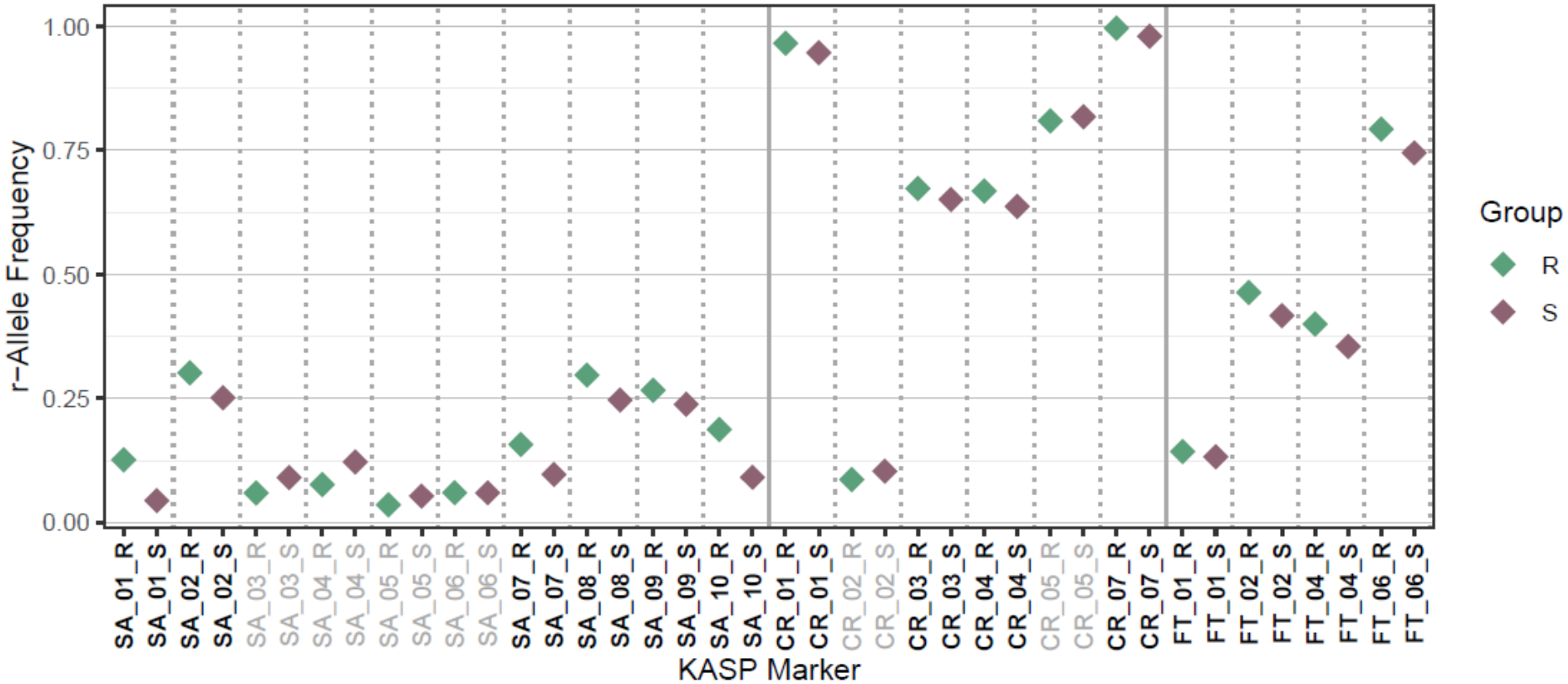
Frequency of the putatively favourable allele (*r*) in resistant/tolerant (R) and susceptible/sensitive (S) groups for the KASP markers evaluated for southern anthracnose resistance (SA), clover rot resistance (CR) and freezing tolerance (FT). Markers where a positive difference is observed are marked in black and bold and indicate an enrichment of the favourable allele in the R group.

**Table 3:** Distribution of genotypes within the resistant/tolerant (R) group and the susceptible/sensitive (S) group. The putatively favourable allele is termed *r* and the putatively susceptible allele *s*; therefore, the *rr* genotype represents plants homozygous for the favourable allele. The difference in allele frequency of the r allele between the R and S groups is reported in the column Diff.

| **Trait** | **Marker** | **R group** |  |  |  | **S group** |  |  |  | **Diff.** |
|  |  | *rr* | *rs* | *ss* | frequency r | *rr* | *rs* | *ss* | frequency r |  |
|---|---|---|---|---|---|---|---|---|---|---|
| SA | SA_01 | 1% | 23% | 76% | 0.126 | 0% | 9% | 91% | 0.044 | 0.082 |
|  | SA_02 | 20% | 20% | 60% | 0.301 | 16% | 18% | 66% | 0.252 | 0.050 |
|  | SA_03 | 1% | 9% | 90% | 0.060 | 4% | 9% | 86% | 0.091 | -0.031 |
|  | SA_04 | 4% | 8% | 89% | 0.076 | 8% | 9% | 83% | 0.122 | -0.046 |
|  | SA_05 | 1% | 6% | 93% | 0.036 | 0% | 11% | 89% | 0.053 | -0.017 |
|  | SA_06 | 1% | 9% | 89% | 0.060 | 1% | 9% | 89% | 0.060 | 0 |
|  | SA_07 | 3% | 25% | 72% | 0.157 | 1% | 18% | 81% | 0.097 | 0.060 |
|  | SA_08 | 20% | 20% | 60% | 0.297 | 17% | 16% | 67% | 0.247 | 0.050 |
|  | SA_09 | 19% | 16% | 65% | 0.266 | 17% | 13% | 70% | 0.238 | 0.028 |
|  | SA_10 | 9% | 19% | 72% | 0.188 | 1% | 17% | 82% | 0.091 | 0.096 |
| CR | CR_01 | 93% | 7% | 0% | 0.966 | 91% | 8% | 1% | 0.947 | 0.019 |
|  | CR_02 | 0% | 17% | 83% | 0.086 | 0% | 21% | 79% | 0.103 | -0.017 |
|  | CR_03 | 48% | 39% | 13% | 0.673 | 45% | 41% | 14% | 0.651 | 0.022 |
|  | CR_04 | 47% | 39% | 14% | 0.668 | 44% | 39% | 17% | 0.637 | 0.031 |
|  | CR_05 | 69% | 24% | 7% | 0.809 | 68% | 27% | 5% | 0.818 | -0.008 |
|  | CR_07 | 99% | 1% | 0% | 0.996 | 96% | 4% | 0% | 0.98 | 0.016 |
| FT | FT_01 | 8% | 13% | 79% | 0.143 | 9% | 8% | 83% | 0.133 | 0.010 |
|  | FT_02 | 21% | 50% | 29% | 0.463 | 17% | 49% | 34% | 0.417 | 0.047 |
|  | FT_04 | 13% | 55% | 33% | 0.400 | 7% | 56% | 37% | 0.355 | 0.045 |
|  | FT_06 | 64% | 31% | 5% | 0.793 | 56% | 38% | 7% | 0.745 | 0.048 |

For SA resistance, six of the ten markers showed a higher frequency of the putatively favourable allele in the R group compared with the S group (Figure 2). The largest allele frequency differences were observed for SA_10, SA_01 and SA_07: 0.096, 0.082 and 0.060, respectively. For CR resistance, four of the six markers showed enrichment of the favourable allele in the R group, although frequency differences between groups were small (0.016 to 0.031). All four FT markers displayed higher frequencies of the favourable allele in tolerant plants than in susceptible plants, with allele frequency differences ranging from 0.010 to 0.048. Overall, the strongest differences between resistant and susceptible groups were observed for markers associated with SA resistance, whereas differences for CR resistance and FT were less pronounced. Accession-specific allele distributions for SA resistance, CR resistance and FT are given in Supplementary Table S5. Raw phenotypic and genotypic data for all individual plants included in the marker validation study are given in Supplementary Datasheet 1.

### 3.2. Validation of KASP markers for southern anthracnose resistance

Consistent with the large allele-frequency differences observed between R and S groups, several SA markers displayed clear genotype–phenotype associations at the individual plant level. Results are shown across all accessions in Figure 3 and separately for each accession in Supplementary Figure S2.

**Figure 3:**
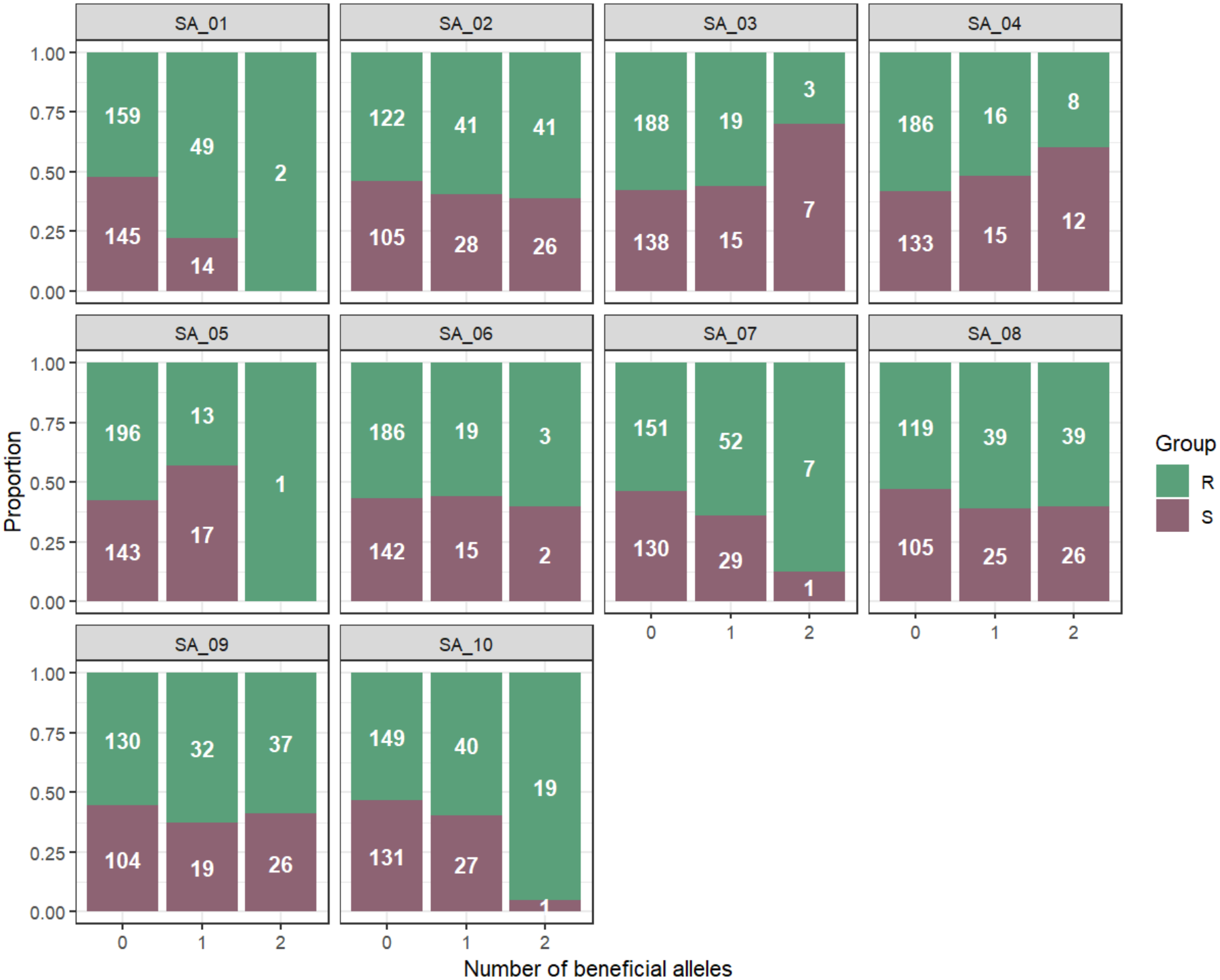
Southern anthracnose (SA) resistance in relation to genotype at KASP markers SA_01 to SA_10 across all accessions. Resistance was evaluated by artificial inoculation and scored as resistant (R, surviving plants) or susceptible (S, dead plants). Genotype classes (0, 1, and 2) represent the number of copies of the putatively favourable resistance allele (*r*): 0 = homozygous susceptible (*ss*), 1 = heterozygous (*rs*), and 2 = homozygous favourable (*rr*).

Among the ten evaluated markers, SA_07 and SA_10 showed the strongest correspondence between marker genotype and disease response across the tested accessions. Both markers appeared to co-segregate with recessive resistance loci, with plants homozygous for the putatively favourable allele consistently displaying increased resistance. Marker SA_10, located on chromosome 3, showed particular promise for MAS, as nearly all plants carrying two copies of the favourable allele were classified as resistant. Interestingly, marker SA_09, located only 107 bp from SA_10, displayed a considerably weaker association with resistance despite showing a relatively strong correlation with SA_10 (Pearson’s r = 0.78, data not shown). This suggests the presence of local recombination events or additional sequence variation affecting linkage with the underlying resistance locus. Marker SA_01 also displayed an interesting segregation pattern. Only two homozygous carriers of the favourable allele were observed, whereas heterozygous genotypes occurred considerably more frequently. This may indicate linkage with a deleterious allele reducing the occurrence of the favourable allele in the homozygous state. Markers SA_02, SA_03, SA_04 and SA_08 showed little evidence of association with resistance in the validation germplasm. These markers were originally selected based on associations observed predominantly in American germplasm, but the expected segregation pattern was not observed within accession Aa5675 from Argentina. Taken together, SA_10 and SA_07 displayed the strongest and most consistent associations with anthracnose resistance and therefore emerged as the most promising candidates for MAS.

### 3.3. Validation of KASP markers for clover rot resistance

Despite modest allele-frequency differences between resistant and susceptible groups, several CR markers were further evaluated at the individual plant level. Results are shown across all accessions in Figure 4 and separately for each accession in Supplementary Figure S3.

**Figure 4:**
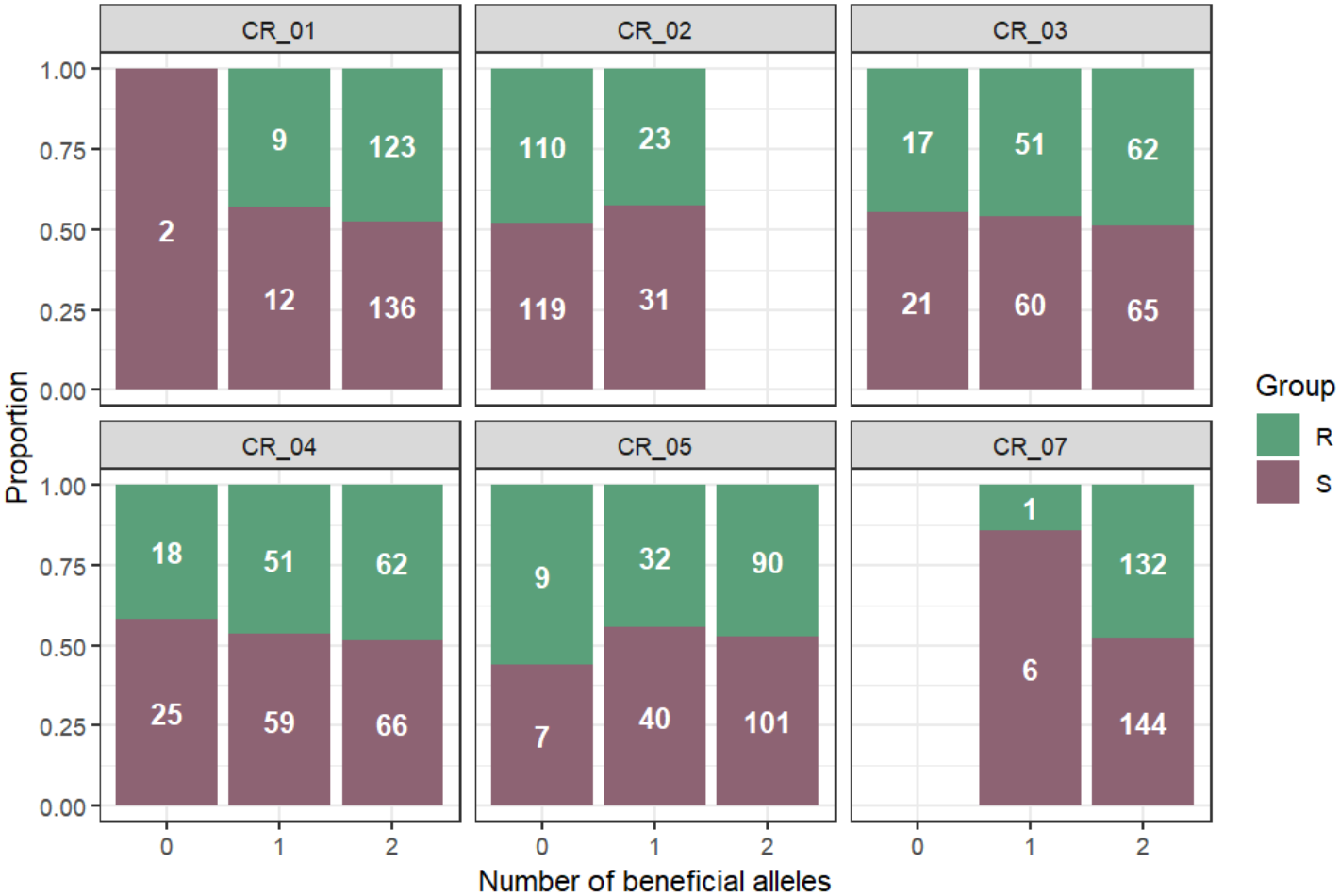
Clover rot (CR) resistance in relation to genotype at KASP markers CR_01 to CR_07 across all accessions. Resistance was evaluated following inoculation and scored as resistant (R, surviving plants) or susceptible (S, dead plants). Genotype classes (0, 1, and 2) represent the number of copies of the putatively favourable resistance allele (*r*): 0 = homozygous susceptible (*ss*), 1 = heterozygous (*rs*), and 2 = homozygous favourable (*rr*).

Four markers (CR_01, CR_03, CR_04 and CR_07) showed higher frequencies of the putatively favourable allele in resistant plants than in susceptible plants. Based on the genotype–phenotype distributions, CR_01 and CR_07 appeared to segregate with loci affecting susceptibility rather than resistance. However, the putatively favourable allele occurred at very high frequencies within the evaluated germplasm, resulting in limited numbers of contrasting genotypes. Consequently, the predictive value of these markers could not be reliably assessed. For CR_02 and CR_07, one genotypic class was absent from the evaluated material, suggesting that the corresponding homozygous genotype may occur at very low frequencies or may be selected against. The remaining markers (CR_03, CR_04 and CR_05) displayed only weak genotype–phenotype relationships and did not clearly distinguish resistant from susceptible plants. Overall, none of the evaluated CR show potential for MAS comparable to that observed for the best-performing SA markers.

### 3.4. Validation of KASP markers for freezing tolerance

Although all FT markers exhibited the expected direction of allele-frequency shifts between tolerant and sensitive groups, genotype–phenotype associations at the individual plant level were generally weak. Results are shown across all accessions in Figure 5 and separately for each accession in Supplementary Figure S4.

**Figure 5:**
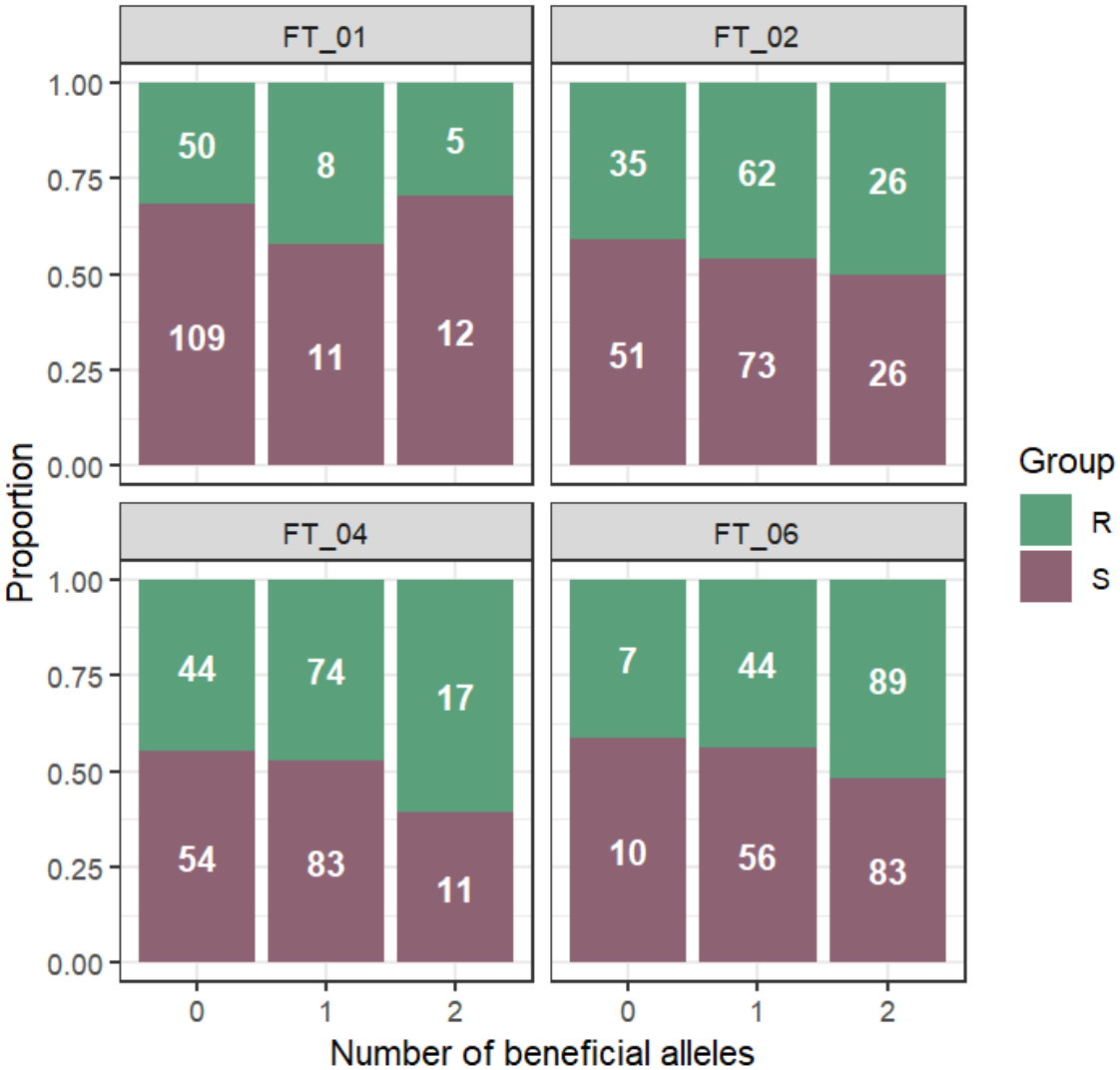
Freezing tolerance (FT) in relation to genotype at KASP markers FT_01 to FT_06 across all accessions. Plants were classified as freezing tolerant (R, surviving plants) or susceptible (S, non-surviving plants). Genotype classes (0, 1, and 2) represent the number of copies of the putatively favourable allele (*r*): 0 = homozygous susceptible (*ss*), 1 = heterozygous (*rs*), and 2 = homozygous favourable (*rr*).

All four FT markers showed higher frequencies of the putatively favourable allele in tolerant plants than in susceptible plants (Table 3). However, differences between groups were modest and individual marker genotypes showed limited correspondence with freezing tolerance phenotypes. None of the evaluated markers consistently distinguished tolerant from susceptible plants across the tested accessions, indicating limited predictive value for MAS. Genotyping success was generally lower for tolerant plants than for susceptible plants. Because most tolerant plants were sampled after the freezing treatment, reduced DNA quality resulting from freezing damage may have negatively affected genotyping quality and contributed to the weaker marker–trait associations observed for FT. Consequently, none of the evaluated FT markers could currently be recommended for implementation in MAS without further validation.

## 4. Discussion

### 4.1. KASP markers can be readily developed from GWAS data in red clover

The present study demonstrates both the potential and the challenges associated with translating GWAS discoveries into breeder-ready KASP markers in red clover. GWAS-derived SNPs were successfully converted into robust KASP assays for SA and CR resistance as well as FT, confirming that genomic resources generated in recent red clover studies can be translated into breeder-friendly genotyping tools. However, successful assay development does not necessarily imply successful marker-assisted selection. A central challenge identified in this study was the transition from accession-level allele frequency differences, which formed the basis of the original GWAS analyses, to prediction of phenotypes at the level of individual plants in unrelated germplasm. While several markers retained the expected direction of association between favourable and unfavourable groups, only a subset displayed sufficiently strong genotype-phenotype relationships to reliably predict individual plant performance (Figure 1). This finding highlights an important limitation of translating GWAS results directly into breeding tools. Marker-trait associations identified in diverse germplasm panels should be viewed as a starting point for marker development rather than direct evidence of breeding utility, and validation at the individual plant level remains essential before implementation in breeding programs (Hasan et al., 2021).

The present study also highlights broader challenges associated with marker development in red clover and other outcrossing forage species. Unlike self-pollinating crops, red clover cultivars and breeding populations consist of highly heterozygous individuals and extensive within-population genetic diversity (Boelt et al., 2015; Bickhart et al., 2022). In addition, large red clover germplasm panels show substantial genetic and phenotypic diversity, as well as adaptation to different breeding environments, which further complicates the transferability of marker–trait associations across genetic backgrounds (Nay et al., 2023). Genetic heterogeneity of the breeding material, quantitative inheritance of many traits, rapid linkage-disequilibrium (LD) decay and population-specific genetic architectures may all reduce the probability that a marker identified in one germplasm set will display consistent predictive value in another (Roldán-Ruiz and Kölliker, 2010; Frey et al., 2022; Zanotto et al., 2023). The latter may be particularly important as the markers evaluated in this study originated from GWAS analyses conducted in the genetically diverse EUCLEG panel and were subsequently validated in a smaller subset of accessions and unrelated breeding material. The limited predictive value observed here may reflect the quantitative nature of the investigated traits, genetic heterogeneity among populations, and the possibility that similar phenotypes are controlled by different loci in different genetic backgrounds. This interpretation is consistent with the suggestion that future GWAS efforts for quantitative traits may benefit from focusing on narrower breeding populations rather than highly diverse germplasm collections (Platten et al., 2019; Zanotto et al., 2023).

### 4.2. KASP-based MAS is feasible for southern anthracnose resistance

Among the three traits evaluated, SA resistance showed the clearest potential for KASP-based MAS. Markers SA_07 and SA_10 displayed the strongest and most consistent associations with resistance, and SA_10 in particular appeared to co-segregate with a recessive resistance locus. This result is consistent with the major QTL for SA resistance reported by Frey et al. (2022), which explained a substantial proportion of phenotypic variation. Traits controlled by one or a few loci with relatively large effects are generally more amenable to MAS than traits governed by many loci with small effects (Collard and Mackill, 2008). The biology of the pathogen may also help to explain the clearer marker–trait associations observed for SA than for the other traits. *C. trifolii*, the causal agent of SA, is a hemibiotrophic pathogen (De Silva et al., 2017). Resistance to biotrophic and hemibiotrophic pathogens often involves specific host–pathogen recognition mechanisms and may therefore be governed by loci with relatively large phenotypic effects (Dean et al., 2012). Such may inherently more accessible for marker-assisted selection than traits governed by many loci with small phenotypic effects.

The difference between SA_09 and SA_10 further illustrates the need for empirical validation of individual SNPs. Although both markers were located only 107 bp apart and showed a relatively strong correlation, SA_10 displayed a much stronger association with resistance than SA_09. This suggests that even closely linked SNPs may differ in their predictive ability, possibly due to local recombination, additional nearby polymorphisms, or differences in linkage phase across genetic backgrounds (Flint-Garcia et al., 2003; Brachi et al., 2011). Consequently, physical proximity to a significant GWAS signal alone should not be considered sufficient evidence for breeding utility and further validation in broader breeding germplasm will be required before routine implementation.

The SA results also emphasize the importance of germplasm selection when developing markers for disease resistance. Resistance sources originating from specific breeding pools, such as the historically important North American resistance sources (Taylor, 2008), may harbour resistance alleles of larger effect and therefore be more amenable to MAS. Similar observations have been reported in alfalfa and other forage legumes, where major resistance loci generally show greater promise for MAS than highly polygenic resistance mechanisms (Pégard et al., 2025).

### 4.3. Limited predictive value of markers for clover rot resistance

In contrast to SA resistance, none of the evaluated markers for CR resistance showed sufficient predictive ability to justify their use in marker-assisted selection at this stage. Although several markers showed slightly higher frequencies of the putatively favourable allele in resistant plants, genotype-phenotype relationships at the individual plant level remained weak. This is consistent with the expected quantitative inheritance of resistance to *S. trifoliorum*, which appears to be controlled by multiple loci with relatively small or background-dependent effects (Vleugels and Van Bockstaele, 2013; Frey et al., 2022). Congruently, complete resistance to CR is not observed in red clover.

Phenotyping for CR resistance is also inherently challenging. Previous studies have shown that environmental and experimental effects can account for a substantial proportion of the observed variation, potentially masking underlying genetic signals (Vleugels and Van Bockstaele, 2013; Frey et al., 2022). Although both the original GWAS study and the present validation used reliable, controlled bioassays, residual experimental noise may limit the power to identify robust marker-trait associations. Future studies would certainly benefit from improved phenotyping accuracy and from repeated assessments of individual plants to reduce false-positive and false-negative classifications. Integration of complementary phenotyping approaches, such as detached-leaf assays alongside whole-plant evaluations, may further improve reliability (Vleugels et al., 2013).

In addition, correction for population structure in the initial GWAS may have reduced the ability to detect loci associated with CR resistance. Northern European germplasm tends to combine enhanced winter survival, FT, and CR resistance (Nay et al., 2023; Ergon and Amdahl, 2024). Consequently, biologically relevant signals associated with adaptation may have been partially removed during correction for geographic population structure (Frey et al., 2022). This possibility deserves further investigation.

Given the apparently polygenic nature of CR resistance, genomic selection and other multi-marker prediction approaches may ultimately be more appropriate than marker-assisted selection based on individual SNPs. Such approaches are specifically designed to capture the cumulative effects of many loci with small individual contributions (Heffner et al. 2009).

### 4.4. Freezing tolerance: strong phenotypic variation but weak marker predictability

Previous work reported substantial phenotypic variation for FT among red clover accessions and identified multiple candidate genomic regions associated with the trait (Zanotto et al., 2023). Nevertheless, the KASP markers evaluated here showed only modest allele-frequency differences between tolerant and sensitive groups and did not reliably predict FT at the individual plant level.

As discussed for CR resistance, a possible explanation is that some of the strongest genetic signals for FT were partially masked through correction for population structure in the original GWAS analyses. FT is closely linked to geographic origin of the germplasm, and while correction for population structure is necessary to minimise false-positive associations, it may also remove part of the true biological signal when traits are strongly correlated with geographic origin.

Technical factors may also have contributed to the weak marker performance. A higher proportion of missing genotype calls was observed for FT markers than for the SA or CR resistance markers. Because many tolerant plants were sampled after completion of the freezing treatment, freezing damage may have affected tissue quality and reduced DNA quality, thereby contributing to lower genotyping success and reduced statistical power.

### 4.5. Implications for future marker development in red clover

The present study highlights a broader pattern observed across forage crop genetics. Numerous GWAS and QTL studies have identified genomic regions associated with agronomic performance, persistence, disease resistance and forage quality traits in red clover, alfalfa and other forage crops (Herrmann et al., 2006; Barrett et al., 2007; Klimenko et al., 2010; Frey et al., 2022; Goettelmann et al., 2023; Pégard et al., 2025; Maity et al., 2026). However, only few studies have progressed beyond locus discovery to rigorous validation of breeder-ready markers.

Evidence from other forage species suggests that marker performance is often strongly population dependent, as was shown for white clover or alfalfa (Barrett et al., 2006; Castonguay et al., 2009). Together, these studies suggest that the principal bottleneck is not the identification of marker-trait associations, but rather the development of markers that retain predictive value across breeding populations and environments. Compared with self-pollinating crops such as soybean, where GWAS-derived loci have successfully been converted into KASP markers for traits such as shade tolerance and seed protein content (Jia et al., 2024; Li et al., 2024), marker development in red clover is complicated by high heterozygosity, complex haplotype structures and extensive within-population diversity.

In conclusion, this proof-of-concept study showed that GWAS-derived SNPs can be converted into breeder-friendly KASP markers in red clover, but that their predictive ability is strongly trait-dependent. Several lessons emerge from this study for future marker development in red clover. First, marker identification should be conducted at the individual plant level. This would provide a more direct assessment of marker effects while reducing potential biases introduced by allele-frequency filtering in GWAS analyses. Second, GWAS for complex traits may benefit from focusing on breeding-relevant germplasm pools rather than highly diverse collections, as different loci may underlie similar phenotypes in different genetic backgrounds, reducing marker transferability (Platten et al., 2019; Zanotto et al., 2023). Third, haplotype-based approaches should be explored in addition to single-SNP analyses, as haplotypes may better capture the genetic architecture of complex traits, particularly in highly heterozygous species with rapid LD decay such as red clover (Zanotto et al., 2023). Finally, validation across independent breeding populations should become a central component of marker-development pipelines, as marker transferability ultimately determines their practical value for marker-assisted selection (Platten et al., 2019).

## Funding

The present study has received funding from the Horizon Europe research and innovation programme under the Grant Agreement N°101081878, Breeding European Legumes for Increased Sustainability (BELIS) and the Swiss State Secretariat for Education, Research and Innovation (SERI).

## Author Contributions

MN conceived and coordinated the study, identified candidate SNPs, coordinated KASP genotyping activities with LGC Genomics, conducted the southern anthracnose bioassay, analysed the marker data, and contributed to manuscript preparation. RK co-conceived the study, led KASP marker design, and contributed to manuscript preparation. ÅE conducted the freezing tolerance experiment and contributed to experimental design, marker selection and manuscript preparation. WL contributed to the experimental design, the southern anthracnose bioassay and data analysis. CG contributed to the data analysis, experimental design and manuscript preparation. TV conducted the clover rot bioassay, contributed to experimental and marker design, interpreted the results, and coordinated the preparation and finalization of the manuscript. All authors contributed to the article and approved the submitted version.

## Data Availability Statement

The datasets generated during and/or analysed during the current study are available in the supplementary materials.

## Acknowledgements

This work was conducted within the BELIS project (www.belisproject.eu). We thank the technical teams at Agroscope, DSV, ILVO, and NMBU for their valuable support in conducting the phenotyping experiments. We also thank LGC Genomics (Berlin, Germany) for KASP assay development and genotyping services. Finally, we acknowledge all partners of the EUCLEG project for generating the phenotypic and genotypic datasets that provided the foundation for SNP discovery and marker development in the present study.

## Conflicts of Interest

The authors declare that the research was conducted in the absence of any commercial or financial relationships that could be construed as a potential conflict of interest.

## Abbreviations

CR: clover rot;
FT: freezing tolerance;
GWAS: genome-wide association study;
KASP: kompetitive allele-specific PCR;
MAS: marker-assisted selection;
R group: resistant/tolerant group;
S group: susceptible/sensitive group;
SA: southern anthracnose;
SNP: single nucleotide polymorphism;
QTL: quantitative trait locus

## Supplementary materials

**Supplementary Data Sheet 1:** Raw phenotypic and genotypic data for all individual plants included in the marker validation study.

**Supplementary Figure S1:**
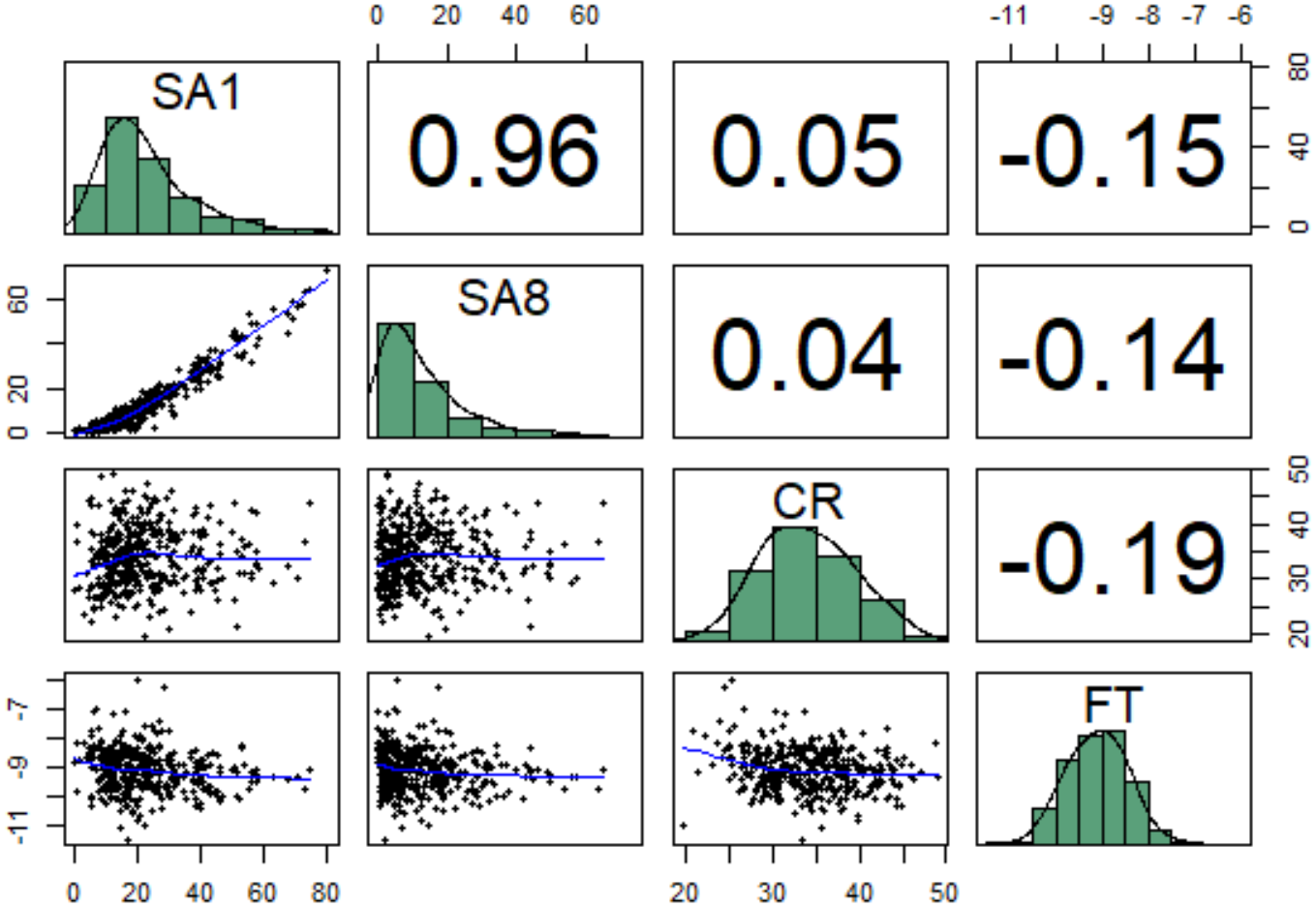
Pairwise Pearson’s correlations between accession-level phenotypic values for southern anthracnose resistance (SA), clover rot resistance (CR) and freezing tolerance (FT) in the EUCLEG diversity panel. SA resistance was assessed as survival following inoculation with a single isolate (SA1) or a mixture of eight isolates (SA8), CR resistance as post-infection survival, and FT as the temperature at which 50% of the individuals within a population died (LT50). Phenotypic data were obtained from Frey et al. (2022) and Zanotto et al. (2023).

**Supplementary Figure S2:**
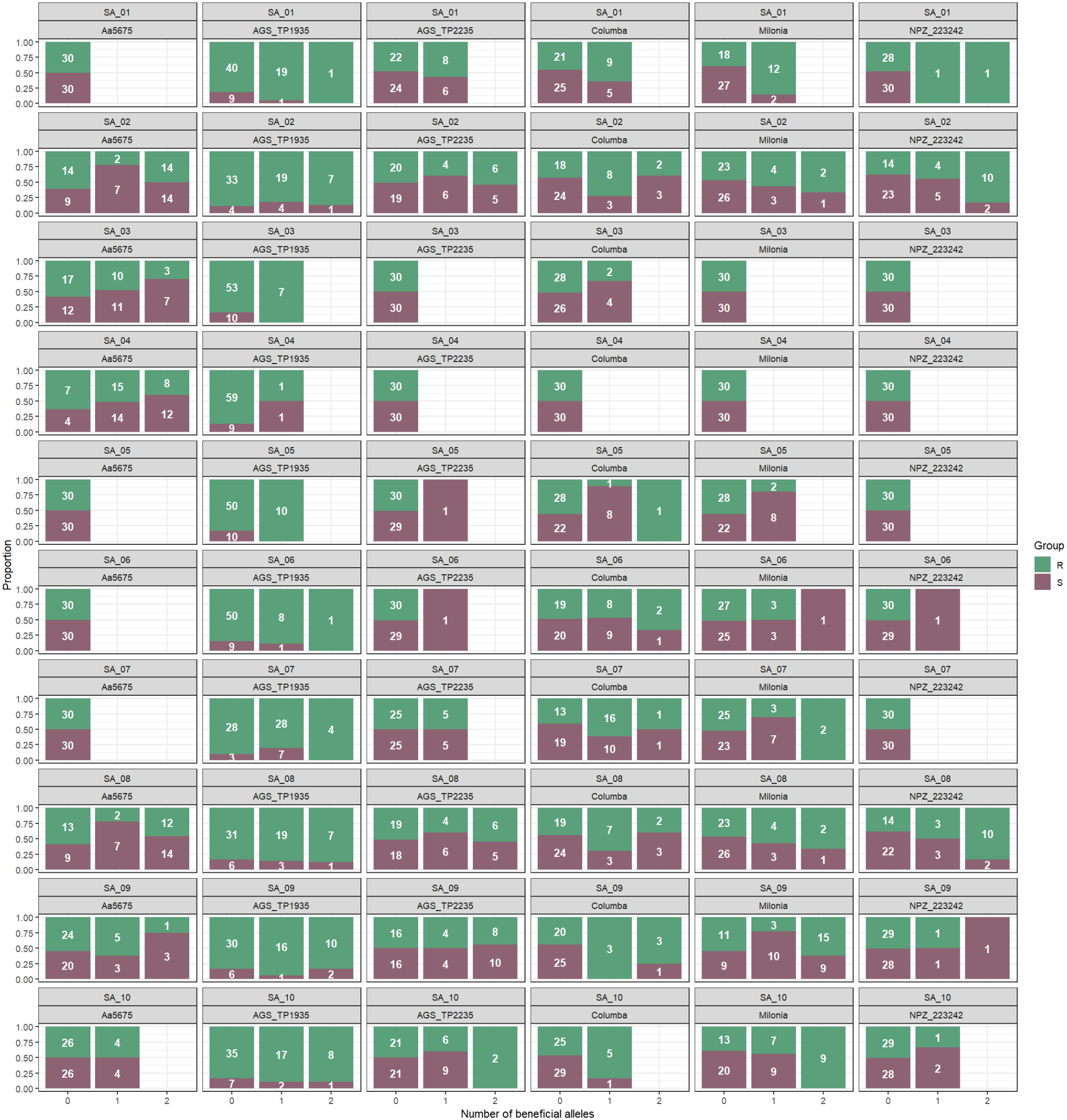
Southern anthracnose (SA) resistance in relation to genotype at KASP markers SA_01 to SA_10 separately for each accession. Resistance was evaluated by artificial inoculation and scored as resistant (R, surviving plants) or susceptible (S, dead plants). Genotype classes (0, 1, and 2) represent the number of copies of the putatively favourable resistance allele (r).

**Supplementary Figure S3:**
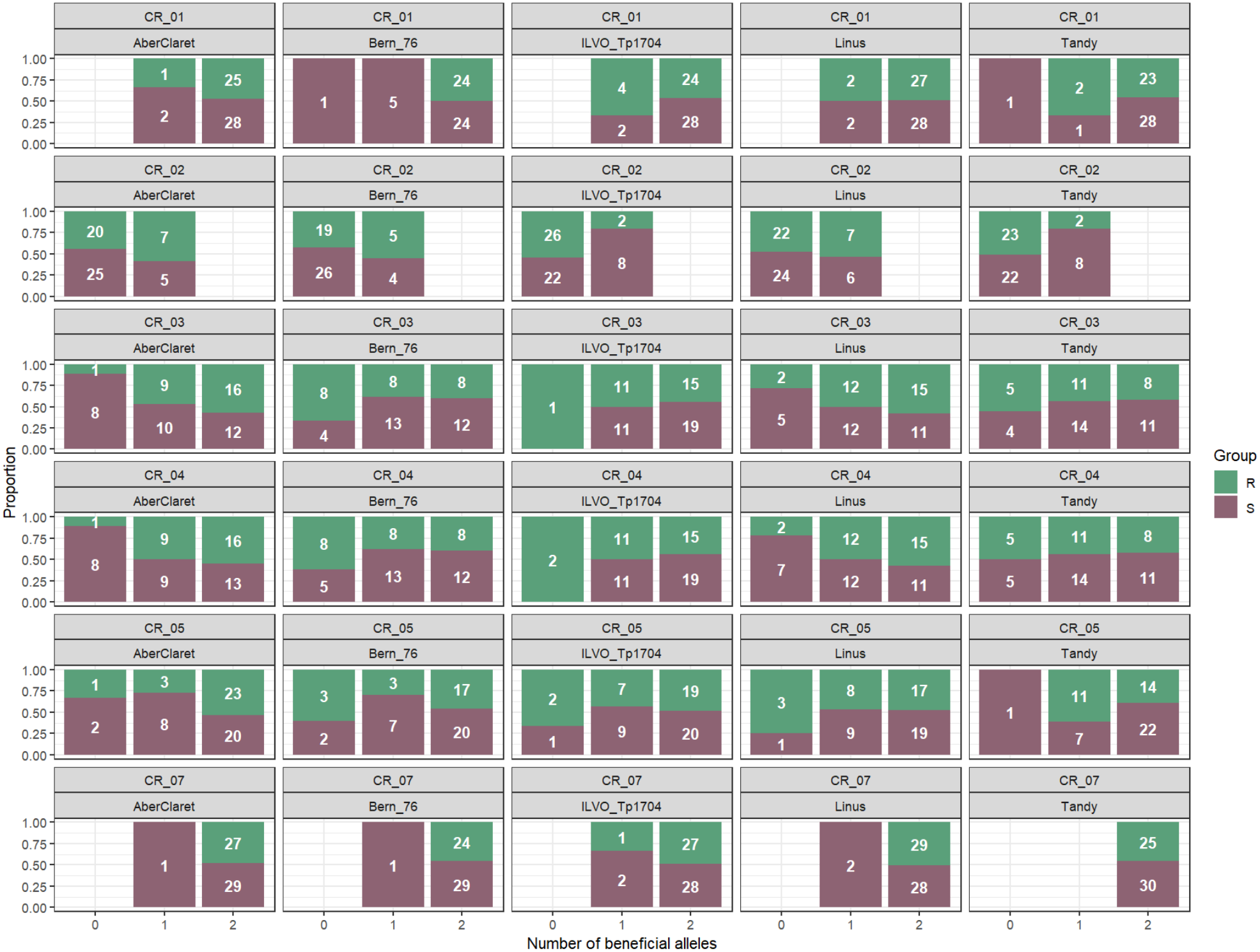
Clover rot (CR) resistance in relation to genotype at KASP markers CR_01 to CR_07 separately for each accession. Resistance was evaluated following inoculation and scored as resistant (R, surviving plants) or susceptible (S, dead plants). Genotype classes (0, 1, and 2) represent the number of copies of the putatively favourable resistance allele (r).

**Supplementary Figure S4:**
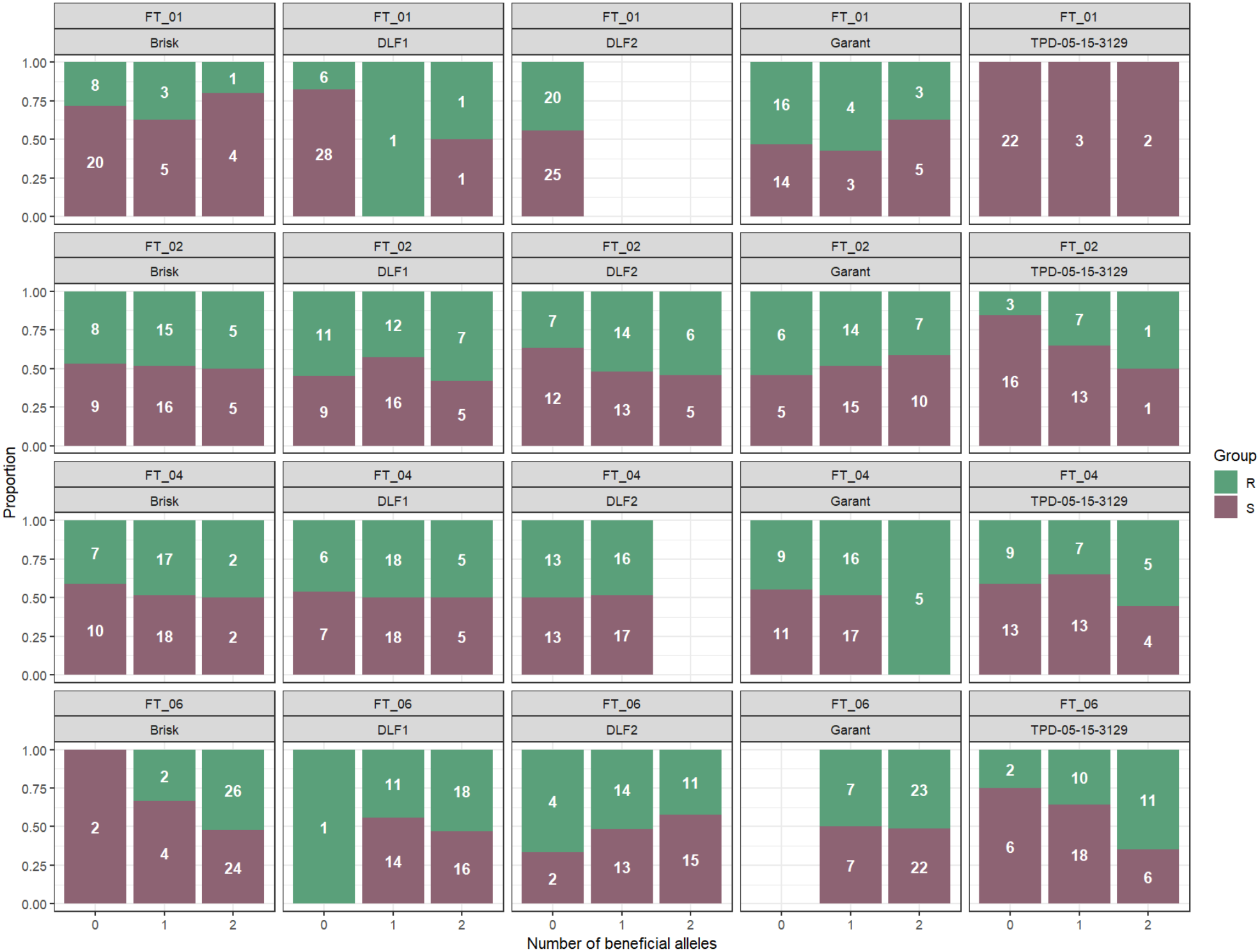
Freezing tolerance (FT) in relation to genotype at KASP markers FT_01 to FT_06 separately for each accession. Plants were classified as freezing tolerant (R, surviving plants) or susceptible (S, non-surviving plants). Genotype classes (0, 1, and 2) represent the number of copies of the putatively favourable allele.

**Supplementary Table S1:** Allele frequency–phenotype plots for candidate SNPs associated with southern anthracnose resistance (SA) in the EUCLEG diversity panel (Frey et al., 2022). The y-axis shows population survival following inoculation after southern anthracnose infection, whereas the x-axis shows allele frequency. Plots are presented for the complete dataset and for relevant geographical subpopulations.

| **SNP** | **All regions combined** | **Swiss and American accessions only** | **Trends by region** |
|---|---|---|---|
| SA_01_HChr3_26771 | Trend in Swiss acc. |  |  |
| SA_02_MChr5_8935017 |  |  |  |
| SA_03_MChr7_6283075 | Trend in American acc. |  |  |
| SA_04_HChr7_33891428 | Trend in American acc. |  |  |
| SA_05_MChr6_6283040 | Little allelic diversity |  |  |
| SA_06_MChr7_9184189 |  |  |  |
| SA_07_MChr2_4421395 |  |  |  |
| SA_08_HChr5_48459195 |  |  |  |
| SA_09_HChr3_52345763v2 |  |  |  |
| SA_10_HChr3_52345870 |  |  |  |

**Supplementary Table S2:** Allele frequency–phenotype plots for candidate SNPs associated with clover rot resistance (CR) in the EUCLEG diversity panel (Frey et al., 2022). The y-axis shows population survival following CR infection, whereas the x-axis shows allele frequency. Plots are presented for the complete dataset and for relevant geographical subpopulations.

| SNP | **All regions (left) and trends by<br>selected European regions (right)** |
|---|---|
| CR_01_MChr1_7249476 | - Trend in almost all material<br>- Small variation in allele freq: 0.85-1<br>- Very strong trend in Swiss material<br>- Not very clear in Central European |
| CR_02_MScaf30853_561 | Weak trend in all origins<br>Swiss acc with low allele freq seem to be resist. |
| CR_03_HChr2_3344027 | - SNP from new genome sequence<br>- Trends mostly in Northern european and Swiss material<br>- Nice variation in allele freq from 0-0.8 |
| CR_04_MScaf509_74106 | SNP from Frey et al. 2022 |
| CR_05_MScaf1864_1986 | SNP from Frey et al. 2022<br>Trend mostly in Northern European material |
| CR_06_MChr6_10632383 | Trend in North European acc |
| CR_07_MScaf1001_30481 | Trends in all material<br>Low allelic variation (0.85-1) |
| CR_08_MScaf399_63604 | Trend mostly in northern European material |

**Supplementary Table S3:** Allele frequency–phenotype plots for candidate SNPs associated with freezing tolerance (FT) in the EUCLEG diversity panel (Zanotto et al., 2023). The y-axis shows LT50, defined as the temperature at which 50% of the individuals within a population died, whereas the x-axis shows allele frequency. Plots are presented for the complete dataset and for relevant geographical subpopulations.

| **SNP** | **All regions combined** | **Czech accessions separately** | **Trends by region** |
|---|---|---|---|
| FT_01_MChr1_10733810 |  |  |  |
| FT_02_MScaf153_142327 |  |  |  |
| FT_03_MScaf1414_9867 |  |  |  |
| FT_04_MChr2_23261531 |  |  |  |
| FT_05_MScaf617_10001 |  |  |  |
| FT_06_MChr1_11608488 |  |  |  |

**Supplementary Table S4:**
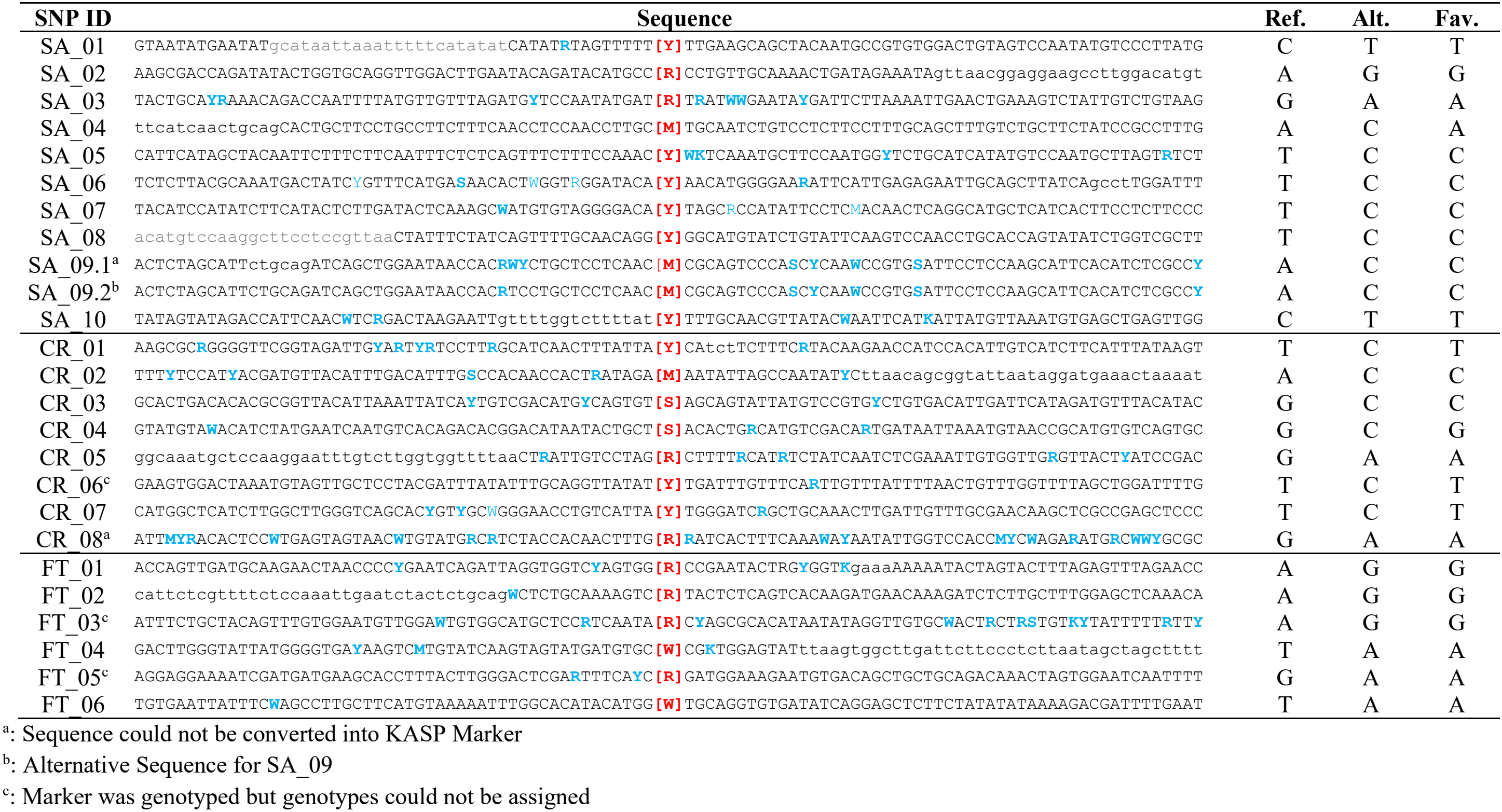
Sequence information of candidate SNPs used for KASP assay design. Flanking polymorphisms are indicated in blue and represented using IUPAC nucleotide codes. Regions unsuitable for primer design due to multiple polymorphisms and/or deletions are shown in lowercase and highlighted in grey. Target SNPs are highlighted in red and enclosed in brackets, and the corresponding nucleotides are indicated for reference (Ref.), alternative (Alt.) and favourable (Fav.) alleles associated to resistance or tolerance.

**Supplementary Table S5:** Accession-specific genotype distributions and differences in favourable allele frequency between resistant and susceptible groups for candidate KASP markers. Genotype distributions are shown separately for the resistant (R) and susceptible (S) groups for each accession and marker. The putatively favourable resistance allele is denoted as r and the putatively susceptible allele as s; consequently, genotype rr represents homozygosity for the putative resistance allele. Missing genotypes are indicated as NA. The difference in r-allele frequency between the resistant and susceptible groups is reported in the column Diff.

| **Trait** | **Marker** | **R group** |  |  |  |  | **S group** |  |  |  |  | **Diff.** |
|  |  | rr | rs | ss | NA | frequency r | rr | rs | ss | NA | frequency r |  |
|---|---|---|---|---|---|---|---|---|---|---|---|---|
| SA | **SA_01** | **2** | **49** | **159** | **0** | **0.126** | **0** | **14** | **145** | **1** | **0.044** | **0.082** |
|  | Aa5675 | 0 | 0 | 30 | 0 | 0.000 | 0 | 0 | 30 | 0 | 0.000 | 0.000 |
|  | Columba | 0 | 9 | 21 | 0 | 0.150 | 0 | 5 | 25 | 0 | 0.083 | 0.067 |
|  | Milonia | 0 | 12 | 18 | 0 | 0.200 | 0 | 2 | 27 | 1 | 0.034 | 0.166 |
|  | NPZ_223242 | 1 | 1 | 28 | 0 | 0.050 | 0 | 0 | 30 | 0 | 0.000 | 0.050 |
|  | AGS_TP1935 | 1 | 19 | 40 | 0 | 0.175 | 0 | 1 | 9 | 0 | 0.050 | 0.125 |
|  | AGS_TP2235 | 0 | 8 | 22 | 0 | 0.133 | 0 | 6 | 24 | 0 | 0.100 | 0.033 |
|  | **SA_02** | **41** | **41** | **122** | **6** | **0.301** | **26** | **28** | **105** | **1** | **0.252** | **0.050** |
|  | Aa5675 | 14 | 2 | 14 | 0 | 0.500 | 14 | 7 | 9 | 0 | 0.583 | -0.083 |
|  | Columba | 2 | 8 | 18 | 2 | 0.214 | 3 | 3 | 24 | 0 | 0.150 | 0.064 |
|  | Milonia | 2 | 4 | 23 | 1 | 0.138 | 1 | 3 | 26 | 0 | 0.083 | 0.055 |
|  | NPZ_223242 | 10 | 4 | 14 | 2 | 0.429 | 2 | 5 | 23 | 0 | 0.150 | 0.279 |
|  | AGS_TP1935 | 7 | 19 | 33 | 1 | 0.280 | 1 | 4 | 4 | 1 | 0.333 | -0.054 |
|  | AGS_TP2235 | 6 | 4 | 20 | 0 | 0.267 | 5 | 6 | 19 | 0 | 0.267 | 0.000 |
|  | **SA_03** | **3** | **19** | **188** | **0** | **0.060** | **7** | **15** | **138** | **0** | **0.091** | **-0.031** |
|  | Aa5675 | 3 | 10 | 17 | 0 | 0.267 | 7 | 11 | 12 | 0 | 0.417 | -0.150 |
|  | Columba | 0 | 2 | 28 | 0 | 0.033 | 0 | 4 | 26 | 0 | 0.067 | -0.033 |
|  | Milonia | 0 | 0 | 30 | 0 | 0.000 | 0 | 0 | 30 | 0 | 0.000 | 0.000 |
|  | NPZ_223242 | 0 | 0 | 30 | 0 | 0.000 | 0 | 0 | 30 | 0 | 0.000 | 0.000 |
|  | AGS_TP1935 | 0 | 7 | 53 | 0 | 0.058 | 0 | 0 | 10 | 0 | 0.000 | 0.058 |
|  | AGS_TP2235 | 0 | 0 | 30 | 0 | 0.000 | 0 | 0 | 30 | 0 | 0.000 | 0.000 |
|  | **SA_04** | **8** | **16** | **186** | **0** | **0.076** | **12** | **15** | **133** | **0** | **0.122** | **-0.046** |
|  | Aa5675 | 8 | 15 | 7 | 0 | 0.517 | 12 | 14 | 4 | 0 | 0.633 | -0.117 |
|  | Columba | 0 | 0 | 30 | 0 | 0.000 | 0 | 0 | 30 | 0 | 0.000 | 0.000 |
|  | Milonia | 0 | 0 | 30 | 0 | 0.000 | 0 | 0 | 30 | 0 | 0.000 | 0.000 |
|  | NPZ_223242 | 0 | 0 | 30 | 0 | 0.000 | 0 | 0 | 30 | 0 | 0.000 | 0.000 |
|  | AGS_TP1935 | 0 | 1 | 59 | 0 | 0.008 | 0 | 1 | 9 | 0 | 0.050 | -0.042 |
|  | AGS_TP2235 | 0 | 0 | 30 | 0 | 0.000 | 0 | 0 | 30 | 0 | 0.000 | 0.000 |
|  | **SA_05** | **1** | **13** | **196** | **0** | **0.036** | **0** | **17** | **143** | **0** | **0.053** | **-0.017** |
|  | Aa5675 | 0 | 0 | 30 | 0 | 0.000 | 0 | 0 | 30 | 0 | 0.000 | 0.000 |
|  | Columba | 1 | 1 | 28 | 0 | 0.050 | 0 | 8 | 22 | 0 | 0.133 | -0.083 |
|  | Milonia | 0 | 2 | 28 | 0 | 0.033 | 0 | 8 | 22 | 0 | 0.133 | -0.100 |
|  | NPZ_223242 | 0 | 0 | 30 | 0 | 0.000 | 0 | 0 | 30 | 0 | 0.000 | 0.000 |
|  | AGS_TP1935 | 0 | 10 | 50 | 0 | 0.083 | 0 | 0 | 10 | 0 | 0.000 | 0.083 |
|  | AGS_TP2235 | 0 | 0 | 30 | 0 | 0.000 | 0 | 1 | 29 | 0 | 0.017 | -0.017 |
|  | **SA_06** | **3** | **19** | **186** | **2** | **0.060** | **2** | **15** | **142** | **1** | **0.060** | **0.000** |
|  | Aa5675 | 0 | 0 | 30 | 0 | 0.000 | 0 | 0 | 30 | 0 | 0.000 | 0.000 |
|  | Columba | 2 | 8 | 19 | 1 | 0.207 | 1 | 9 | 20 | 0 | 0.183 | 0.024 |
|  | Milonia | 0 | 3 | 27 | 0 | 0.050 | 1 | 3 | 25 | 1 | 0.086 | -0.036 |
|  | NPZ_223242 | 0 | 0 | 30 | 0 | 0.000 | 0 | 1 | 29 | 0 | 0.017 | -0.017 |
|  | AGS_TP1935 | 1 | 8 | 50 | 1 | 0.085 | 0 | 1 | 9 | 0 | 0.050 | 0.035 |
|  | AGS_TP2235 | 0 | 0 | 30 | 0 | 0.000 | 0 | 1 | 29 | 0 | 0.017 | -0.017 |
|  | **SA_07** | **7** | **52** | **151** | **0** | **0.157** | **1** | **29** | **130** | **0** | **0.097** | **0.060** |
|  | Aa5675 | 0 | 0 | 30 | 0 | 0.000 | 0 | 0 | 30 | 0 | 0.000 | 0.000 |
|  | Columba | 1 | 16 | 13 | 0 | 0.300 | 1 | 10 | 19 | 0 | 0.200 | 0.100 |
|  | Milonia | 2 | 3 | 25 | 0 | 0.117 | 0 | 7 | 23 | 0 | 0.117 | 0.000 |
|  | NPZ_223242 | 0 | 0 | 30 | 0 | 0.000 | 0 | 0 | 30 | 0 | 0.000 | 0.000 |
|  | AGS_TP1935 | 4 | 28 | 28 | 0 | 0.300 | 0 | 7 | 3 | 0 | 0.350 | -0.050 |
|  | AGS_TP2235 | 0 | 5 | 25 | 0 | 0.083 | 0 | 5 | 25 | 0 | 0.083 | 0.000 |
|  | **SA_08** | **39** | **39** | **119** | **13** | **0.297** | **26** | **25** | **105** | **4** | **0.247** | **0.050** |
|  | Aa5675 | 12 | 2 | 13 | 3 | 0.481 | 14 | 7 | 9 | 0 | 0.583 | -0.102 |
|  | Columba | 2 | 7 | 19 | 2 | 0.196 | 3 | 3 | 24 | 0 | 0.150 | 0.046 |
|  | Milonia | 2 | 4 | 23 | 1 | 0.138 | 1 | 3 | 26 | 0 | 0.083 | 0.055 |
|  | NPZ_223242 | 10 | 3 | 14 | 3 | 0.426 | 2 | 3 | 22 | 3 | 0.130 | 0.296 |
|  | AGS_TP1935 | 7 | 19 | 31 | 3 | 0.289 | 1 | 3 | 6 | 0 | 0.250 | 0.039 |
|  | AGS_TP2235 | 6 | 4 | 19 | 1 | 0.276 | 5 | 6 | 18 | 1 | 0.276 | 0.000 |
|  | **SA_09** | **37** | **32** | **130** | **11** | **0.266** | **26** | **19** | **104** | **11** | **0.238** | **0.028** |
|  | Aa5675 | 1 | 5 | 24 | 0 | 0.117 | 3 | 3 | 20 | 4 | 0.173 | -0.056 |
|  | Columba | 3 | 3 | 20 | 4 | 0.173 | 1 | 0 | 25 | 4 | 0.038 | 0.135 |
|  | Milonia | 15 | 3 | 11 | 1 | 0.569 | 9 | 10 | 9 | 2 | 0.500 | 0.069 |
|  | NPZ_223242 | 0 | 1 | 29 | 0 | 0.017 | 1 | 1 | 28 | 0 | 0.050 | -0.033 |
|  | AGS_TP1935 | 10 | 16 | 30 | 4 | 0.321 | 2 | 1 | 6 | 1 | 0.278 | 0.044 |
|  | AGS_TP2235 | 8 | 4 | 16 | 2 | 0.357 | 10 | 4 | 16 | 0 | 0.400 | -0.043 |
|  | **SA_10** | **19** | **40** | **149** | **2** | **0.188** | **1** | **27** | **131** | **1** | **0.091** | **0.096** |
|  | Aa5675 | 0 | 4 | 26 | 0 | 0.067 | 0 | 4 | 26 | 0 | 0.067 | 0.000 |
|  | Columba | 0 | 5 | 25 | 0 | 0.083 | 0 | 1 | 29 | 0 | 0.017 | 0.067 |
|  | Milonia | 9 | 7 | 13 | 1 | 0.431 | 0 | 9 | 20 | 1 | 0.155 | 0.276 |
|  | NPZ_223242 | 0 | 1 | 29 | 0 | 0.017 | 0 | 2 | 28 | 0 | 0.033 | -0.017 |
|  | AGS_TP1935 | 8 | 17 | 35 | 0 | 0.275 | 1 | 2 | 7 | 0 | 0.200 | 0.075 |
|  | AGS_TP2235 | 2 | 6 | 21 | 1 | 0.172 | 0 | 9 | 21 | 0 | 0.150 | 0.022 |
| CR | **CR_01** | **123** | **9** | **0** | **1** | **0.966** | **136** | **12** | **2** | **0** | **0.947** | **0.019** |
|  | AberClaret | 25 | 1 | 0 | 1 | 0.981 | 28 | 2 | 0 | 0 | 0.967 | 0.014 |
|  | Linus | 27 | 2 | 0 | 0 | 0.966 | 28 | 2 | 0 | 0 | 0.967 | -0.001 |
|  | Bern_76 | 24 | 0 | 0 | 0 | 1.000 | 24 | 5 | 1 | 0 | 0.883 | 0.117 |
|  | Tandy | 23 | 2 | 0 | 0 | 0.960 | 28 | 1 | 1 | 0 | 0.950 | 0.010 |
|  | ILVO_Tp1704 | 24 | 4 | 0 | 0 | 0.929 | 28 | 2 | 0 | 0 | 0.967 | -0.038 |
|  | **CR_02** | **0** | **23** | **110** | **0** | **0.086** | **0** | **31** | **119** | **0** | **0.103** | **-0.017** |
|  | AberClaret | 0 | 7 | 20 | 0 | 0.130 | 0 | 5 | 25 | 0 | 0.083 | 0.046 |
|  | Linus | 0 | 7 | 22 | 0 | 0.121 | 0 | 6 | 24 | 0 | 0.100 | 0.021 |
|  | Bern_76 | 0 | 5 | 19 | 0 | 0.104 | 0 | 4 | 26 | 0 | 0.067 | 0.038 |
|  | Tandy | 0 | 2 | 23 | 0 | 0.040 | 0 | 8 | 22 | 0 | 0.133 | -0.093 |
|  | ILVO_Tp1704 | 0 | 2 | 26 | 0 | 0.036 | 0 | 8 | 22 | 0 | 0.133 | -0.098 |
|  | **CR_03** | **62** | **51** | **17** | **3** | **0.673** | **65** | **60** | **21** | **4** | **0.651** | **0.022** |
|  | AberClaret | 16 | 9 | 1 | 1 | 0.788 | 12 | 10 | 8 | 0 | 0.567 | 0.222 |
|  | Linus | 15 | 12 | 2 | 0 | 0.724 | 11 | 12 | 5 | 2 | 0.607 | 0.117 |
|  | Bern_76 | 8 | 8 | 8 | 0 | 0.500 | 12 | 13 | 4 | 1 | 0.638 | -0.138 |
|  | Tandy | 8 | 11 | 5 | 1 | 0.563 | 11 | 14 | 4 | 1 | 0.621 | -0.058 |
|  | ILVO_Tp1704 | 15 | 11 | 1 | 1 | 0.759 | 19 | 11 | 0 | 0 | 0.817 | -0.057 |
|  | **CR_04** | **62** | **51** | **18** | **2** | **0.668** | **66** | **59** | **25** | **0** | **0.637** | **0.031** |
|  | AberClaret | 16 | 9 | 1 | 1 | 0.788 | 13 | 9 | 8 | 0 | 0.583 | 0.205 |
|  | Linus | 15 | 12 | 2 | 0 | 0.724 | 11 | 12 | 7 | 0 | 0.567 | 0.157 |
|  | Bern_76 | 8 | 8 | 8 | 0 | 0.500 | 12 | 13 | 5 | 0 | 0.617 | -0.117 |
|  | Tandy | 8 | 11 | 5 | 1 | 0.563 | 11 | 14 | 5 | 0 | 0.600 | -0.038 |
|  | ILVO_Tp1704 | 15 | 11 | 2 | 0 | 0.732 | 19 | 11 | 0 | 0 | 0.817 | -0.085 |
|  | **CR_05** | **90** | **32** | **9** | **2** | **0.809** | **101** | **40** | **7** | **2** | **0.818** | **-0.008** |
|  | AberClaret | 23 | 3 | 1 | 0 | 0.907 | 20 | 8 | 2 | 0 | 0.800 | 0.107 |
|  | Linus | 17 | 8 | 3 | 1 | 0.750 | 19 | 9 | 1 | 1 | 0.810 | -0.060 |
|  | Bern_76 | 17 | 3 | 3 | 1 | 0.804 | 20 | 7 | 2 | 1 | 0.810 | -0.006 |
|  | Tandy | 14 | 11 | 0 | 0 | 0.780 | 22 | 7 | 1 | 0 | 0.850 | -0.070 |
|  | ILVO_Tp1704 | 19 | 7 | 2 | 0 | 0.804 | 20 | 9 | 1 | 0 | 0.817 | -0.013 |
|  | **CR_07** | **132** | **1** | **0** | **0** | **0.996** | **144** | **6** | **0** | **0** | **0.980** | **0.016** |
|  | AberClaret | 27 | 0 | 0 | 0 | 1.000 | 29 | 1 | 0 | 0 | 0.983 | 0.017 |
|  | Linus | 29 | 0 | 0 | 0 | 1.000 | 28 | 2 | 0 | 0 | 0.967 | 0.033 |
|  | Bern_76 | 24 | 0 | 0 | 0 | 1.000 | 29 | 1 | 0 | 0 | 0.983 | 0.017 |
|  | Tandy | 25 | 0 | 0 | 0 | 1.000 | 30 | 0 | 0 | 0 | 1.000 | 0.000 |
|  | ILVO_Tp1704 | 27 | 1 | 0 | 0 | 0.982 | 28 | 2 | 0 | 0 | 0.967 | 0.015 |
| FT | **FT_01** | **5** | **8** | **50** | **86** | **0.143** | **12** | **11** | **109** | **18** | **0.133** | **0.010** |
|  | TPD-05-15-3129 | 0 | 0 | 0 | 29 | 0.000 | 2 | 3 | 22 | 3 | 0.130 | -0.130 |
|  | Brisk | 1 | 3 | 8 | 18 | 0.208 | 4 | 5 | 20 | 1 | 0.224 | -0.016 |
|  | Garant | 3 | 4 | 16 | 7 | 0.217 | 5 | 3 | 14 | 8 | 0.295 | -0.078 |
|  | DLF1 | 1 | 1 | 6 | 22 | 0.188 | 1 | 0 | 28 | 1 | 0.034 | 0.153 |
|  | DLF2 | 0 | 0 | 20 | 10 | 0.000 | 0 | 0 | 25 | 5 | 0.000 | 0.000 |
|  | **FT_02** | **26** | **62** | **35** | **26** | **0.463** | **26** | **73** | **51** | **0** | **0.417** | **0.047** |
|  | TPD-05-15-3129 | 1 | 7 | 3 | 18 | 0.409 | 1 | 13 | 16 | 0 | 0.250 | 0.159 |
|  | Brisk | 5 | 15 | 8 | 2 | 0.446 | 5 | 16 | 9 | 0 | 0.433 | 0.013 |
|  | Garant | 7 | 14 | 6 | 3 | 0.519 | 10 | 15 | 5 | 0 | 0.583 | -0.065 |
|  | DLF1 | 7 | 12 | 11 | 0 | 0.433 | 5 | 16 | 9 | 0 | 0.433 | 0.000 |
|  | DLF2 | 6 | 14 | 7 | 3 | 0.481 | 5 | 13 | 12 | 0 | 0.383 | 0.098 |
|  | **FT_04** | **17** | **74** | **44** | **14** | **0.400** | **11** | **83** | **54** | **2** | **0.355** | **0.045** |
|  | TPD-05-15-3129 | 5 | 7 | 9 | 8 | 0.405 | 4 | 13 | 13 | 0 | 0.350 | 0.055 |
|  | Brisk | 2 | 17 | 7 | 4 | 0.404 | 2 | 18 | 10 | 0 | 0.367 | 0.037 |
|  | Garant | 5 | 16 | 9 | 0 | 0.433 | 0 | 17 | 11 | 2 | 0.304 | 0.130 |
|  | DLF1 | 5 | 18 | 6 | 1 | 0.483 | 5 | 18 | 7 | 0 | 0.467 | 0.016 |
|  | DLF2 | 0 | 16 | 13 | 1 | 0.276 | 0 | 17 | 13 | 0 | 0.283 | -0.007 |
|  | **FT_06** | **89** | **44** | **7** | **9** | **0.793** | **83** | **56** | **10** | **1** | **0.745** | **0.048** |
|  | TPD-05-15-3129 | 11 | 10 | 2 | 6 | 0.696 | 6 | 18 | 6 | 0 | 0.500 | 0.196 |
|  | Brisk | 26 | 2 | 0 | 2 | 0.964 | 24 | 4 | 2 | 0 | 0.867 | 0.098 |
|  | Garant | 23 | 7 | 0 | 0 | 0.883 | 22 | 7 | 0 | 1 | 0.879 | 0.004 |
|  | DLF1 | 18 | 11 | 1 | 0 | 0.783 | 16 | 14 | 0 | 0 | 0.767 | 0.017 |
|  | DLF2 | 11 | 14 | 4 | 1 | 0.621 | 15 | 13 | 2 | 0 | 0.717 | -0.096 |

## Notes

### Competing Interest Statement

The authors have declared no competing interest.

